# Investigation of Distal Lung Tissue Reveals Restricted Microbial Diversity in Advanced Lung Disease

**DOI:** 10.64898/2026.12.02.769020

**Authors:** Sophia R. Levan, Paul Wolters, Jasleen Kukreja, Michael A. Matthay, Joe DeRisi

## Abstract

Muco-obstructive diseases are characterized by recurrent cycles of infection and inflammation that lead to progressive tissue damage. These changes are associated with an increased abundance of pathogenic bacteria in the sputum and bronchoalveolar lavage fluid of patients with cystic fibrosis (CF) and chronic obstructive pulmonary disease (COPD)^1–5^. Given the compositional changes in the airway microbiome and structural damage observed in advanced CF and COPD^6^, we hypothesized that distal lung tissue from patients with advanced CF and COPD would be dominated by bacterial pathogens. To test this hypothesis, metagenomic RNA sequencing (mNGS) was performed on distal lung tissue from 70 patients with advanced lung disease. Unlike bronchoalveolar lavage fluid and sputum^1–4^, distal lung tissue from patients with CF and COPD showed limited evidence of microbial colonization.

## Manuscript

Distal lung tissue was collected from patients with advanced CF (n=20) and COPD (n=30) who underwent lung transplantation at UCSF Medical Center between 2013 and 2023. Twenty patients with advanced idiopathic pulmonary fibrosis (IPF) and healthy adult organ donors, who donated lung tissue for research (n=15), were included as controls (Table 1). Tissue sections from patients with CF and COPD were primarily from the right lower lobe (90% and 58%, respectively), while sections from IPF patients were primarily from the right upper lobe (65%). CF tissue sections were collected earlier in the study period (8.1 +/-2.4 years), reflecting the decline in CF lung transplantation at UCSF Medical Center following the introduction of CFTR modulators.

**TABLE 1:** Distal lung tissue was collected from patients with IPF, COPD, and CF who underwent transplant at UCSF Medical Center between 2013-2023.

|  | **Healthy<br>(n=15)** | **IPF<br>(n=20)** | **COPD<br>(n=30)** | **CF<br>(n=20)** |
|---|---|---|---|---|
| *Age (median, sd)* | 41 ± 8.2 | 65 ± 5.7 | 65 ± 5.3 | 33.5 ± 11.4 |
| *Male (n, %)* | 9 (60%) | 16 (80%) | 16 (53%) | 9 (45%) |
| *Biopsy Site* |  |  |  |  |
| *RUL* |  | 13 (65%) | 6 (20%) | 0 (0%) |
| *RLL* |  | 3 (15%) | 18 (60%) | 18 (90%) |
| *Other* |  | 4 (20%) | 6 (20%) | 2 (10%) |
| *Years since collection (median, sd)* | 1.1 ± 0.5 | 3.4 ± 2.4 | 3.8 ± 3.3 | 8.1 ± 2.4 |

To determine the abundance and diversity of microbes in distal lung tissue, 20-mg sections were manually dissected and homogenized. RNA was extracted using the Zymo DNA/RNA kit, and human rRNA was depleted. To ensure uniform extraction of microbial RNA, a mock community of 8 bacteria and 2 fungi was diluted 1:1000 and added to 20 mg of healthy lung tissue. To quantify very low abundance microbial taxa, non-microbial RNA standards were spiked in to our extracted RNA prior to library preparation as previously described^7^. RNA libraries were sequenced on an Illumina NovaSeq to a depth of approximately 64 million reads per sample. The SeqtoID mNGS analysis platform (formerly CZID) was used to identify bacterial, fungal, and viral sequences. To ensure high-quality alignments, taxa were excluded if they had less than 85%, 95%, or 99% nucleotide identity for viruses, eukaryotes, or bacteria, respectively. Methods and code can be found at https://github.com/srlevan/DeRisi_TissueMicrobiome_2026.

Analysis of the mNGS data revealed very low microbial diversity and absolute abundance of microbes in all of our distal lung tissue samples. After stringent quality control filtering, microbes were detected in 7 of the 15 healthy lungs, 4 of the 30 COPD lungs, 10 of the 20 CF lungs, and none of the 20 IPF lungs (Figure 1A, limit of detection 0.02 pg). Of note, the majority of the IPF lung tissue was from the right upper lobe, while most CF and COPD sections were from the right lower lobe. These results are consistent with previous studies that demonstrate lower bacterial loads in IPF and COPD lung tissue^8,9^. Moreover, while individual bacteria have a dry weight ranging from 0.01-0.5 pg^10^, 67 of 70 diseased lung tissues samples had <1 pg of microbial nucleic acid in a 20-mg tissue section. In addition to low microbial abundance, distal lung tissue also had low bacterial diversity (Figure 1B). *Pseudomonas* was the dominant bacterial genus in 10 of the 21 lung tissue sections where microbes were detected (Figure 1B).

**FIGURE 1:**
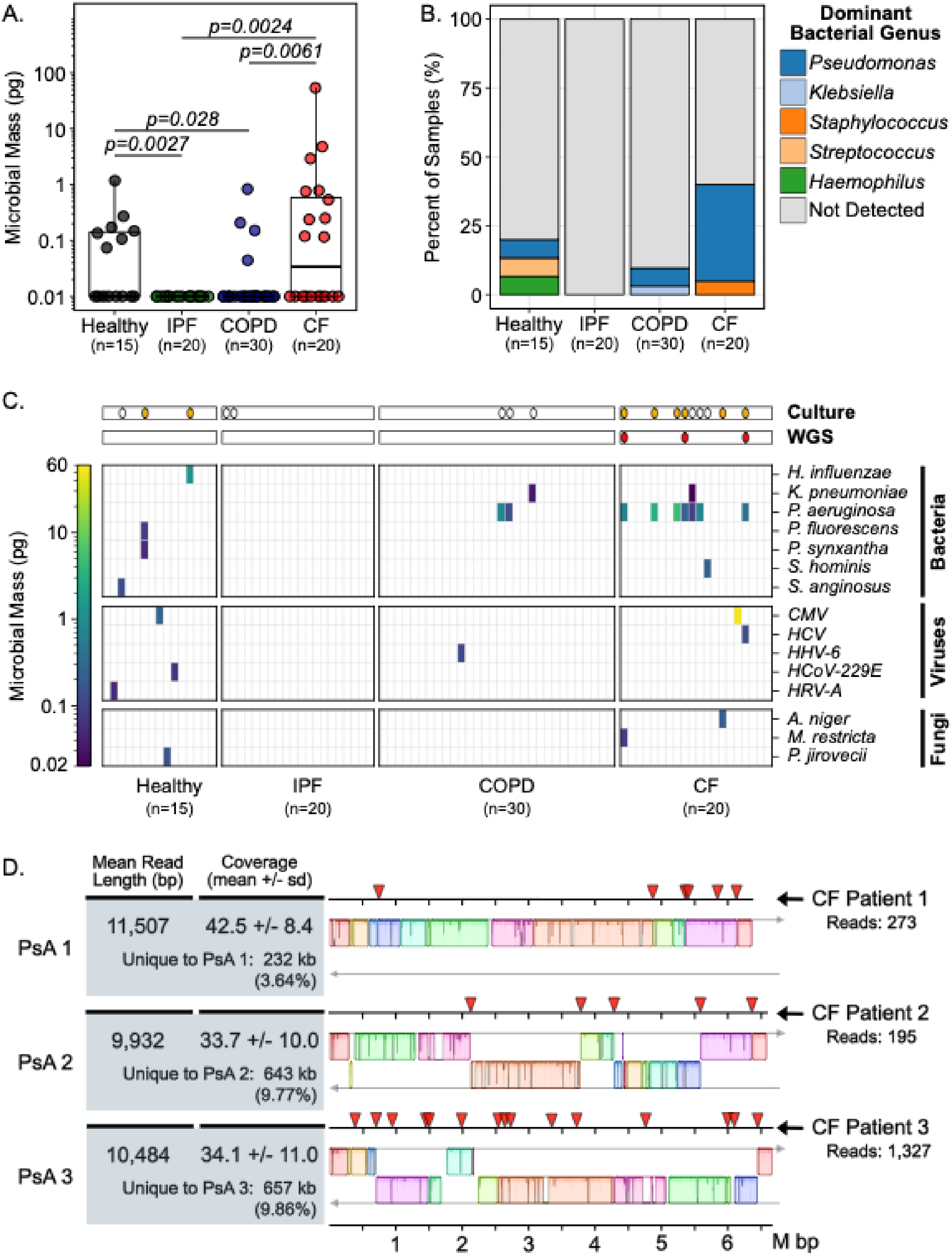
Metagenomic RNA sequencing (nMGS) revealed very low microbial diversity and absolute abundance of microbes in distal lung tissue. A. Microbial mass was quantified in 20-mg section of distal lung tissue. B. Dominant bacterial genus identified by nMGS in distal lung tissue samples. C. Heatmap summarizing the bacterial, viral and fungal species quantified by nMGS in individual samples. Yellow circles indicate tissue with viable microbes isolated on culture. Empty circles indicate culture negative tissue. Red circles indicate the samples that underwent whole genome sequencing (WGS). D. Progressive Mauve alignment of our three PsA genomes revealed inversions and rearrangements among the 16 shared local collinearity blocks. Assembly statistics for each genome are summarized in the grey boxes along with the number of base pairs that were unique to each genome. Red arrows indicate where short reads from nMGS sequencing of patient tissue aligned to the assembled PsA genomes.

The presence of bacterial RNA does not necessarily imply the presence of viable cells. To test for viable bacteria, 20-mg of adjacent tissue were sectioned and plated homogenate on blood agar plates. Bacteria were isolated from 2 of 3 healthy tissue sections and 5 of 8 CF distal lung tissue sections in which bacterial RNA was detected (Figure 1C). Fungi were cultured from the CF patient with aspergillus RNA. However, we were unable to isolate bacteria from any of the COPD (n=3) or IPF (n=2) distal lung tissue sections (Figure 1C), consistent with our observations at the nucleic acid level.

To determine if the bacterial isolates were the same strains detected by metagenomic sequencing, whole genome sequencing was performed on three *Pseudomonas aeruginosa* isolates from CF tissue sections (Figure 1C).

High molecular weight DNA was extracted and sequenced on the PacBio Revio. Reads were filtered and trimmed with fastplong (v0.2.2; ∼22,000 reads per genome, mean length ∼10 kb) and assembled with hifiasm (v0.25.0-r726), yielding a single contig per genome at 30–40X coverage (Figure 1D). Genomes are available under NCBI BioProject PRJNA1539927. The three genomes shared a pairwise average nucleotide identity (ANI) of 99.18–99.27% (FastANI v1.32), consistent with pairwise whole-genome alignments that aligned 89.0– 94.7% of each genome at 99.39–99.47% mean identity (MUMmer v3.1). Despite this high sequence similarity, a progressive Mauve alignment (v1.1.3) showed extensive structural rearrangement (Figure 1D). The ∼5.64 Mb core genome was divided into 16 locally collinear blocks, 7–11 of which were inverted between isolate pairs. In addition, each genome carried 232–658 kb (3.6–9.9%) of genome-specific sequence (Figure 1D).

Short reads from our nMGS-sequencing of three patients were then aligned to the whole genome sequences of the corresponding isolate (Bowtie2 v2.5.5, Figure 1D). Although coverage was sparse, 1,327 short reads (total of 19,419 bp) from CF patient 3 aligned to PsA isolate 3 (Figure 1D) including reads from ilvD, nadB, lapD, and ssrA. These findings suggest that the metagenomic reads originate from the same *P. aeruginosa* strain recovered in our tissue culture. Despite increased microbial abundance in the airways and extensive tissue damage in advanced CF and COPD, distal lung tissue remains largely protected from microbial colonization.

Overall, these findings highlight the limitations of using sputum or bronchoalveolar lavage fluid to draw conclusions about microbial communities in the distal lung and suggest that distal lung tissue remains largely devoid of microbes, even in advanced disease.

## Acknowledgements

CZ Biohub SF, UCSF Global Biorepository, Cystic Fibrosis Foundation

## References

1. Cuthbertson, L. et al. Lung function and microbiota diversity in cystic fibrosis. Microbiome 8, 45 (2020).

2. Sethi, S., Maloney, J., Grove, L., Wrona, C. & Berenson, C. S. Airway inflammation and bronchial bacterial colonization in chronic obstructive pulmonary disease. Am J Respir Crit Care Med 173, 991–998 (2006).

3. Zemanick, E. T. et al. Airway microbiota across age and disease spectrum in cystic fibrosis. Eur Respir J 50, 1700832 (2017).

4. Dicker, A. J. et al. The sputum microbiome, airway inflammation, and mortality in chronic obstructive pulmonary disease. J Allergy Clin Immunol 147, 158–167 (2021).

5. Thornton, C. S. et al. Airway bacterial community composition in persons with advanced cystic fibrosis lung disease. Journal of Cystic Fibrosis 22, 623–629 (2023).

6. Natalini, J. G., Singh, S. & Segal, L. N. The dynamic lung microbiome in health and disease. Nat Rev Microbiol 21, 222–235 (2023).

7. Zinter, M. S., Mayday, M. Y., Ryckman, K. K., Jelliffe-Pawlowski, L. L. & DeRisi, J. L. Towards precision quantification of contamination in metagenomic sequencing experiments. Microbiome 7, 62 (2019).

8. Valenzi, E. et al. Topographic heterogeneity of lung microbiota in end-stage idiopathic pulmonary fibrosis: the Microbiome in Lung Explants-2 (MiLEs-2) study. Thorax 76, 239–247 (2021).

9. Kitsios, G. D. et al. Microbiome in lung explants of idiopathic pulmonary fibrosis: a case–control study in patients with end-stage fibrosis. Thorax 73, 481–484 (2018).

10. Loferer-Krößbacher, M., Klima, J. & Psenner, R. Determination of Bacterial Cell Dry Mass by Transmission Electron Microscopy and Densitometric Image Analysis. Applied and Environmental Microbiology 64, 688–694 (1998).

